# Wild coffee genetic resources of the Democratic Republic of the Congo: diversity, distribution and conservation priorities

**DOI:** 10.64898/2026.12.09.772633

**Authors:** An-Sofie Tas, Jean-Léon Kambale, Justin Anio Asimonyio, Yves Hatangi, Ithe Mwanga Mwanga, Jonas Depecker, Robrecht Bollen, Filip Vandelook, Olivier Honnay, Piet Stoffelen

## Abstract

The Democratic Republic of the Congo (DRC) is both a primary center of origin for cultivated Robusta coffee (*Coffea canephora*) and a major reservoir of wild *Coffea* diversity, yet information on the distribution, ecology and conservation status of its wild coffee genetic resources remains fragmented. We compiled 1,596 unique occurrence records for the twelve indigenous *Coffea* and *Psilanthus* species of the DRC, including two endemics and a recently discovered, yet undescribed taxon (*P*. spec. “Yangambi”), to provide the first country-level assessment of their distribution, climate niches, and conservation status. While most species show broad distributions across the country, *C. kivuensis* and *C. eugenioides* are restricted to submontane and montane areas and *C. dactylifera* and *P.* spec. “Yangambi” to lowland forests of the north-central region, with corresponding narrow climate envelopes that may heighten their vulnerability to climate change. Preliminary IUCN Red List assessments indicate generally high extinction risk, particularly, once area of occupancy rather than range extent alone is considered. The majority of occurrence records fell outside protected areas, and overlay with forest-cover and land-use projection data showed that several species, notably *C. congensis*, *C. eugenioides,* and *P. mannii*, are already substantially affected by deforestation, while *C. brevipes* and *C. kivuensis* face the greatest projected forest loss by 2100. A complementarity-based prioritization analysis identified Yangambi Biosphere reserve, forest surrounding Ubundu, Kahuzi-Biega National Park, Itombwe Natural Reserve, and Virunga National Park as priority areas for in-situ conservation. Our findings also reveal substantial sampling gaps and taxonomic uncertainty for several species, and call for renewed field surveys alongside expanded ex-situ conservation, particularly through the INERA Yangambi field gene bank. Safeguarding DRC’s wild coffee diversity is critical not only for national conservation planning but also for the long-term climate resilience of the global coffee sector.

## 1. Introduction

Coffee belongs to a diverse genus comprising more than 100 species distributed across tropical Africa and the western Indian Ocean islands (Davis et al., 2006), alongside the closely related genus Psilanthus (Hamon et al., 2017). Despite this diversity, global coffee production relies almost exclusively on two species, with *Coffea arabica* accounting for about two thirds of the global production and *C. canephora* the remaining one third (International Coffee Organization, 2024). This narrow genetic base leaves the coffee sector poorly equipped to face the mounting pressure of climate change on global production. Climate change is expected to reduce suitable cultivation areas, alter pest and disease dynamics, and affect coffee quality across many producing regions (Bunn et al., 2015; Ovalle-Rivera et al., 2015; Pham et al., 2019; Kath et al., 2021; Jawo et al., 2023). In this context, Crop Wild Relatives (CWRs), wild species related to domesticated crops, are increasingly recognized as valuable reservoirs of genetic diversity for crop improvement. Because of their close genetic relationship with cultivated crops, CWRs often harbor adaptive traits that have been lost during domestication and breeding bottlenecks (Maxted et al., 1997; Zhang et al., 2017; Tapaça et al., 2023).

Understanding the distribution and climate niches occupied by wild coffee species is a critical first step, as it helps to identify populations and species that may be preadapted to warmer or drier conditions and that could inform both future cultivation strategies and breeding for climate resilience (Bunn et al., 2015; Davis et al., 2021). Wild coffee species have already contributed useful traits for resistance to drought and important diseases, including coffee berry disease (*Colletotrichum kahawae*), coffee wilt disease (*Gibberella xylarioides*), and coffee leaf rust (*Hemileia vastatrix*) (Avelino et al., 2015; Carvalho et al., 2017; Mulindwa et al., 2022; Bawin et al., 2025). However, significant knowledge gaps remain regarding the diversity, ecology, and utilization potential of coffee CWRs (Satori et al., 2022). Several alternative species have been investigated for their cultivation potential and some are used as minor crop species, including *C. liberica*, *C. eugenioides*, *C. racemosa*, *C. stenophylla* and *C. zanguebariae*, while *C. congensis* has contributed to breeding programmes resulting in the hybrid Congusta (C. canephora × C. congensis) (N’Guetta et al., 2006; van Zonneveld et al., 2016; Davis et al., 2020; Davis et al., 2021; Bertrand et al., 2022; Davis et al., 2022). Nevertheless, the potential and adaptive traits of most wild coffee species remain poorly understood.

The Democratic Republic of Congo (DRC) is both a historically important coffee-producing country and one of the world’s major centers of wild *Coffea* diversity. Coffee has long played a significant role in the country’s economy, ranking among its most important export commodities during the 1970s and 1980s (Bopoko et al., 2024). Although production declined substantially following decades of political instability, coffee remains an important component of the agricultural sector (Broeckhoven et al., 2025). The DRC is also recognized as the center of origin of cultivated Robusta coffee (*C. canephora*) (Leplae, 1936; International Trade Centre, 2021). Since the 1930s, the National Agricultural Study and Research Institute (INERA: Institute National pour l’Étude et la recherche Agronomique; formerly INEAC) in Yangambi has played a pioneering role in the selection, breeding, and dissemination of Robusta coffee (Berthaud and Charrier, 1988). The institute continues to maintain one of the world’s most important ex-situ coffee collections, conserving both cultivated material and wild accessions of coffee species indigenous to the DRC (Verleysen et al., 2023; Bollen et al., 2024).

The country harbors eight indigenous *Coffea* species, including *C. canephora*, *C. brevipes*, *C. congensis*, *C. liberica*, *C. mayombensis*, *C. eugenioides*, *C. kivuensis,* and *C. dactylifera*, the latter two being endemic to the country (Robbrecht et al., 2025). In addition, four species formerly assigned to the genus *Coffea (*Davis et al., 2011) are now included within its sister genus *Psilanthus*: *P. mannii*, *P. lebrunianus,* and *P. sapinii,* and a newly discovered yet to be described species *P.* spec. “Yangambi” (Robbrecht et al., 2025). Recent research in the DRC has primarily focused on *C. canephora*, revealing substantial differentiation and variation in genetics and agronomic traits among wild and cultivated populations, reflecting its role as the center of origin of cultivated Robusta and making it a key reservoir of Robusta genetic resources for cultivation (Depecker et al., 2023; Verleysen et al., 2023; Bollen et al., 2024; Hatangi et al., 2026). More recently, a study has highlighted the ecological, phylogenetic, and sensory significance of the endemic species *C. dactylifera* (Tas et al., 2026) and other indigenous species, particularly *C. liberica*, and to a lesser extent *C. congensis*, *C. eugenioides,* and *C. kivuensis*, have already been investigated for their cultivation potential (van Zonneveld and Solano, 2016; Davis et al., 2022), underscoring the DRC’s broader relevance as a source of consumable coffee genetic resources. Moreover, the species *C. brevipes*, *C. congenis*, *C. mayombensis*, and *C. liberica* are close genetic relatives to *C. canephora*, while *C. dactylifera*, *C. eugenioides,* and *C. kivuensis* are close genetic relatives to *C. arabica* (Bawin et al., 2021; Tas et al., 2026). Despite these advances, information on the distribution, ecology, conservation status, and potential utilization of most wild coffee species in the DRC remains fragmented and incomplete.

Addressing these knowledge gaps is particularly urgent because coffee CWRs face increasing threats in their natural habitats. Although the Congo Basin remains one of the largest continuous tropical forest systems on Earth, satellite-based analyses indicate that forest loss has accelerated since the early 2000s (Hansen et al., 2013; Turubanova et al., 2018).

Deforestation in the DRC is primarily associated with smallholder agriculture that supports rural livelihoods, alongside growing pressures from fuelwood extraction, mining activities, and infrastructure development (Tyukavina et al., 2018). Continued population growth is expected to maintain these pressures, resulting in persistent forest degradation, fragmentation, and habitat isolation ( Yuh et al., 2024; White et al., 2025; Fesenmeyer et al., 2026). Such trends are especially concerning given that most coffee species are already considered threatened with extinction in the wild and that conservation efforts remain inadequate (Davis et al., 2019). Global IUCN Red list assessments are available for all indigenous coffee species of DRC, with the exception of *P. sapinii* and the recently discovered *P.* spec. “Yangambi”, and most show declining population trends, with *C. kivuensis* listed as Endangered and *C. dactylifera* as Vulnerable (Chadburn & Davis et al., 2017a–j; O’Sullivan et al., 2020).

The DRC hosts a large protected-area network, including internationally recognized conservation areas and community managed conservation areas (UNEP-WCMC and IUCN, 2026). Protected areas play a crucial role in safeguarding forest biodiversity and may provide important refugia for wild coffee species (Jago et al., 2023; Nowakowski et al., 2023). However, while protected areas within the DRC long resisted deforestation due to their remoteness, currently they are not succeeding in holding back deforestation at their boundaries, and are increasingly affected by habitat degradation, caused by agricultural expansion, mining activities, and conflict, potentially compromising their effectiveness for long-term in situ conservation (Ladewig, 2026). While ex situ conservation can be complementary for safeguarding coffee genetic resources, in situ conservation is indispensable because it allows populations to continue evolving under natural environmental conditions, thereby maintaining adaptive genetic diversity (Maxted and Brehm, 2023). Understanding the extent to which wild coffee species occur within protected areas is therefore critical for evaluating current conservation coverage and identifying priority areas for future conservation action.

Documenting the distribution and ecology of wild coffee species is a fundamental prerequisite for their effective conservation and sustainable use. Such knowledge provides the foundation for national conservation strategies, supports evidence-based policymaking and facilitates the identification of genetic resources that may contribute to future crop improvement. A country-level assessment is particularly relevant because the conservation and management of plant genetic resources are largely implemented within national policy frameworks and under national sovereignty over genetic resources (Allen et al., 2018).

In this study we provide the first country-level assessment of the diversity, distribution, climate niches, and conservation of wild coffee genetic resources of the DRC. Specifically, we aim to: (1) document their geographical distribution and climate envelope; (2) perform a preliminary country-level extinction risk assessment; (3) evaluate the current in-situ protection status through the analyses of protected area coverage and exposure to deforestation; and (4) suggest priority areas for in situ conservation based on a systematic conservation prioritization approach.

## 2. Material and methods

### 2.1 Study species

Eight *Coffea (C. canephora*, *C. brevipes*, *C. congensis*, *C. liberica*, *C. mayombensis*, *C. eugenioides*, *C. kivuensis, and C. dactylifera)*, and four Psilanthus species (*P. lebrunianus*, *P. mannii*, *P. sapinii* and *P*. spec. “Yangambi”) are indigenious to the DRC.. Among these, *C. kivuensis*, *C. dactylifera* and *P*. spec. “Yangambi” are endemic to the country. The latter represents a recently discovered species that is currently in the process of formal taxonomic description. Hereafter, we use the term ‘coffee’ species to refer collectively to members of both the *Coffea* and *Psilanthus* genera, as they share the typical ‘coffee bean’ seed. The genera can be distinguished based on floral morphology. *Coffea* is characterized by a short, broad corolla tube shorter than the corolla lobes, with both stamens and style exerted beyond the tube. In contrast, *Psilanthus* has a long, narrow corolla tube exceeding the length of the corolla lobes, anthers included within the tube (with only the tip occasionally visible between the lobes), and a short style fully enclosed within the corolla tube. Corolla tube and leaf blades are also generally thinner than in *Coffea*. Beyond floral morphology, additional characteristics distinguishing each species are summarized in Table S1.

The majority of *Coffea* species in the DRC occur in lowland to mid-elevation tropical rainforests (Robbrecht et al., 2025, flore d’Afrique centrale). Typical submontane or montane species include *C. kivuensis* and *C. eugenioides*. *C. brevipes* has been reported to show a broad altitudinal amplitude, ranging from lowland to montane tropical rainforest. In contrast, *C. dactylifera*, *C. congensis*, *P. lebrunianus,* and *P.* spec. “Yangambi” have been classified as predominantly lowland species. *C. congensis* is associated with periodically flooded habitats in lowland tropical rainforest, occurring, particularly on the periodically flooded river- and sandbanks on the islands of the Congo river and its principal tributaries. *P. mannii* has been reported to occur from dense tropical rainforests to seasonally dry forests. *P. sapinii,* a still poorly documented species, seems to be primarily associated with gallery forests. Morphological variation among species encompasses differences in growth form, leaf morphology, floral characters and seed size (Table 1; Robbrecht et al., 2025). *C. canephora* and *C. liberica* have a broad altitudinal as well as ecological spectrum resulting in a wide distribution from wet rainforest to seasonally dry rain forests and gallery forests. Finally, the distribution and ecology of *C. mayombensis* within the DR Congo is still poorly documented and the species’ delimitation is still under revision.

**Table 1.** Overview of some key morphological traits of the DRC coffee species (adapted from Flore d’Afrique Centrale (Robbrecht et al., 2025, flore d’Afrique centrale)), values between brackets are extremes.

| **Species** | Habit | Height (m) | Leaf shape | Leaf length (cm) | Leaf width (cm) | calyculi number | Seed size (mm) |
|---|---|---|---|---|---|---|---|
| ***Coffea***: short corolla tube, stamens exserted, style exserted, leaf blade thicker |  |  |  |  |  |  |  |
| *C. brevipes* | Shrub | 0.4-3(-4) | Obovate (rarely elliptic) | (7-)13-25(-26.5) | (3-)5-9 | 1 | 8-14 x 4-10 |
| *C. canephora* | Shrub or treelet | 2-12 | Elliptic to broadly elliptic (rarely obovate | (12-)16-27(-40) | (4-)8-11(-22) | 1 | (5-)7-11.5(-13) x 5-8(-9.5) |
| *C. liberica* | Tree (or treelet) | Up to 20 | Elliptic to broadly elliptic or obovate | (13-)17-40 | (5-)6.5-19(-20.5) | 2(3) | 10-20(-23) x 5-9 |
| *C. dactylifera* | Shrub | 1.5-3 | Elliptic (rarely obovate) | 9-14 | 4-6 | 2 | 6-8 x 5.5 |
| *C. congensis* | Shrub | (1-)2-4(-5) | Elliptic to narrowly elliptic (rarely narrowly obovate) | (5-)7-16(-22.5) | (2.2-)3-6(-7) | 2 | 9-16 x 5-10 |
| *C. kivuensis* | Shrub | 2-10 | Elliptic | (6-)11-12 | (1.8-)2.5-4 | 2 | (8-)11-18 x 7-8 |
| *C. mayombensis* | Shrub or treelet | 1-4(-6) | Narrowly obovate to obovate leaf | 7-16.5 | 3-6.5 | 2 | 9-14 x 6-9 |
| *C. eugenioides* | Shrub | 4.5-6 | Elliptic | 2-10.5(-12) | 0.8-5.5 | 2 | 6-10 x 4.5-7 |
| ***Psilanthus***: long corolla tube with stamens included within, short style, thinner leaf blade |  |  |  |  |  |  |  |
| *P. lebrunianus* | Shrub | 0.8-2.5 | Elliptic to broadly elliptic | 4-10(-10.2) | (1.5-)2-4.5(-5.1) | 1-2(-4) | 5-7 x 5.5-6.5 |
| *P*. spec. “Yangambi” | Shrub | Up to 4 | Elliptic | 7-12 | 2-4 | 1 | 7 x 5 |
| *P. mannii* | Shrub | (0.6-)1-5 | Elliptic to obovate | 8-15 | 3-7.5 | 2 | 14-18 x 7-8.5 |
| *P. sapinii* | Shrub | unknown | Elliptic to obovate | 8-18(-18.5) | 5-6.5(-7) | 2 | 6-11±6 |

### 2.2 Occurrences data and mapping

Occurrence records were compiled from herbarium specimens and recent field surveys conducted between 2011 and 2025 through a collaboration between Meise Botanic Garden (Meise BG), K.U. Leuven, INERA (Yangambi, DRC) and the Centre de Surveillance de la Biodiversité (CSB) of the University of Kisangani across multiple locations in the Democratic Republic of the Congo (DRC). These records were complemented with occurrence data obtained from herbarium samples stored in herbaria world wide (BM: Natural History Museum, London, UK, BR: Meise Botanic Garden, Belgium, BRLU: Meise Botanic Garden/ Université Libre de Bruxelles, Belgium, C: Natural History Museum of Denmark, University of Copenhagen, Denmark, COI: Universidade de Coimbra, Portugal, K: Royal Botanic Gardens, Kew, UK, LUKI: Institut National pour l’Étude et la Recherche Agronomiques (INERA), Luki, DR Congo, LWIRO: Centre de Recherche en Sciences Naturelles (CRSN), Lwiro, DR Congo, MO: Missouri Botanical Garden, St. Louis, USA, P: Muséum national d’Histoire naturelle, Paris, France, YBI: Institut National pour l’Étude et la Recherche Agronomiques (INERA), Yangambi, DR Congo). Geographic coordinates were georeferenced where necessary and subsequently verified manually for spatial accuracy. Erroneous records and records representing cultivated specimens were removed during a manual data-cleaning process.

The final dataset comprised 1,940 occurrence records, including 1,036 records for *C. canephora*, 236 for *C. liberica*, 184 for *C. dactylifera*, 137 for *C. brevipes*, 76 for *C. kivuensis*, 66 for *C. congensis*, 57 for *P. lebrunianus*, 46 for *P.* spec. “Yangambi”, 45 for *P. mannii*, 35 for *C. eugenioides*, 14 for *C. mayombensis*, and 8 for *P. sapinii*. Removing duplicate coordinates further refined the dataset to 1,596 unique occurrences (*C. canephora*: 889, *C. liberica*: 183, *C. dactylifera*: 148, *C. brevipes*: 117, *P*. *mannii*: 44, *P. lebrunianus*: 43, *C. congensis*: 43, *P.* spec. “Yangambi“: 43, *C. kivuensis*: 35, *C. eugenioides*: 31, *C. mayombensis*: 12, *P. sapinii*: 8). Species distribution maps were generated in QGIS 3.40 Bratislava (QGIS.org, 2024). Administrative boundary shapefiles were obtained from IGISMAP, while protected areas were visualized using shapefiles provided by United Nations Environment Programme World Conservation Monitoring Centre (UNEP-WCMC) and International Union for Conservation of Nature (IUCN) (2026).

To identify areas of high *Coffea* species diversity across the DRC, a 50 × 50 km grid was generated in QGIS 3.40 (QGIS.org, 2024). Occurrence records were spatially joined to the grid based on their geographic coordinates, and species richness was calculated for each grid cell as the number of unique *Coffea* species recorded within it. The resulting richness values were mapped to visualize the spatial distribution of diversity across the country and to identify diversity hotspots of particular relevance for conservation.

### 2.3 *Coffea* climate envelopes

To characterize species-specific climatic requirements, duplicate occurrence records located within 1 km of each other were removed to reduce spatial sampling bias. This filtering reduced the dataset to 450 records for climatic analyses (*C. canephora:* 74, *C. liberica:* 122, *C. dactylifera:* 38, *C. brevipes*: 47, *C. kivuensis*: 13, *P. mannii*: 39, *C. eugenioides*: 29, *P.* spec. “Yangambi”: 12). *C. mayombensis* and *P. sapinii* were excluded from the analysis due to the sparsity of their records. The filtered occurrence dataset was then extracted against the 19 bioclimatic variables from the WorldClim v2.1 dataset (Fick & Hijmans, 2017) at a spatial resolution of 1 km.

To estimate the species climatic niches, four Worldclim variables (Fick & Hijmans, 2017) were selected: BIO1 (annual mean temperature), BIO4 (temperature seasonality), BIO12 (annual precipitation), and BIO15 (precipitation seasonality). These variables were chosen to provide a pragmatic summary of climatic requirements, following previous climate-modelling studies on *Coffea* (Davis et al., 2021, 2023; Tas et al., 2026). Ridgeline density plots were produced in RStudio (version 2026.05.0) using the *ggridges* package (Wilke, 2024).

### 2.4 IUCN preliminary country level assessment

To provide preliminary conservation assessments at the national level, species were evaluated following the guidelines and criteria of the IUCN Red List of Threatened Species (IUCN Standards and Petitions Committee, 2024). Criterion B was applied, by assessing the geographical range via the Extent of Occurrence (EOO) (Criterion B1) and Area of Occupancy (AOO) (Criterion B2) per species. Following IUCN guidelines, AOO was estimated using a grid cell size of 2 × 2 km (4 km²), which represents the standard scale for Red List assessments. The resulting EOO and AOO values were used as a basis for preliminary country-level evaluations of extinction risk.

### 2.5 Protection status and deforestation risk

To assess the current conservation status of each species, unique occurrence records were overlaid with protected-area polygons obtained from the UNEP-WCMC and IUCN (2026) and spatially joined based on geographic location in QGIS 3.40 (QGIS.org, 2024). For each species, the proportion of occurrence records located within protected areas was calculated. In addition, protected areas were ranked according to the number of unique *Coffea* species recorded within their boundaries to identify sites of highest species diversity. Because the level of protection differs among protected areas, we also recorded their IUCN management categories (I–VI), which range from strictly protected areas to multiple-use areas where sustainable human activities are permitted. This information was included in the summary to provide additional context on the degree of protection associated with each site.

To assess the potential impact of deforestation on wild *Coffea* populations in the Democratic Republic of the Congo (DRC), occurrence records were overlaid with the global forest cover map for the year 2000 and the annual forest cover change dataset (2000–2025) developed by Hansen et al. (2013). Records were flagged as potentially affected by deforestation if they fell within grid cells with less than 30% forest cover in 2000, or in areas where forest loss was determined between 2000 and 2025. All flagged records were then inspected manually using high-resolution imagery in Google Earth to verify whether they were located in areas substantially affected by deforestation.

To estimate future risk, we predicted the percentage of occurrences likely to be affected by anthropogenic forest degradation by 2100. For this, we used the LUH2-ISIMIP2b harmonized global land-use dataset (2015–2100) (Chini et al., 2020) under the RCP 6.0 scenario, which is an intermediate to high emissions pathway (van Vuuren et al., 2011), to quantify projected changes in primary rainforest cover associated with future land-use pressures. Occurrences were flagged as at risk if primary rainforest cover was projected to decline by more than 25% points by 2100 relative to 2015. Records already identified as deforested under present-day conditions were excluded from this analysis.

For each species, we calculated the proportion of occurrence records affected by present-day deforestation, as well as the proportion projected to be at risk by 2100, relative to the total number of occurrence records. Results were visualized using stacked horizontal bar charts generated with the ggplot2 R package (Wickham, 2016), showing the percentage of occurrences in forest, deforested, and future at risk categories. Because recent records are considerably denser as a result of intensified sampling effort, we also generated results based exclusively on historical records (up to 2010, prior to renewed sampling efforts initiated by the botanical garden in 2011), to provide a more balanced assessment of deforestation risk that is less biased by recent sampling intensity.

### 2.6 Priority areas for in situ conservation

To identify priority regions for conservation among currently documented occurrences, a complementarity-based selection analysis was conducted on the species biodiversity grid (see 2.2, 50 × 50 km). The analysis aimed to identify the minimum number of grid cells required to represent each wild *Coffea* species of the DRC in at least three distinct grid cells. This target of three cells was chosen as a pragmatic minimum, reflecting common practice in CWRgap analyses (Castañeda-Álvarez et al., 2016; Ramírez-Villegas et al., 2010), while remaining achievable given the sparsity of occurrence data for most species. *P. sapinii* was excluded from this analysis due to the extreme sparsity of available occurrence records, the most recent of which dates to 1952. A reassessment of the species’ current occurrence is needed before a complementarity analysis can be meaningfully conducted.

Occurrence points were spatially joined to the grid to produce a species-by-grid-cell incidence matrix, recording the number of occurrences of each species per grid cell. This analysis was performed twice, once using the full occurrence dataset and once only occurrences confirmed to be located in currently forested areas (see 2.5), to assess whether prioritized areas remained consistent when restricting the analysis to occurrences with a higher likelihood of representing extant populations. Minimum-set reserve selection was performed in R (version 2026.05.0) using the *prioritizr* package (Hanson et al., 2024), which solves nature reserve design problems using integer linear programming. Each grid cell was treated as a planning unit with uniform cost, and each species was treated as a conservation feature with a representation target of three occupied grid cells. The problem was formulated as a minimum set objective, identifying the smallest set of planning units meeting all species targets, and solved as a binary integer linear programming problem using the *lp_solve* solver (Csárdi and Berkelaar, 2024), accessed via the *lpSolveAPI* R package (Konis et al., 2026). The resulting set of selected grid cells, representing the minimum spatial configuration meeting the target of three occupied cells per species, was visualized in QGIS (QGIS.org, 2024).

## 3. Results

### 3.1 Distribution maps

A total of 1,596 unique occurrence records were compiled for the 12 indigenous (*Coffea*: 8, *Psilanthus*: 4) species of the Democratic Republic of the Congo (DRC), and were used to generate species distribution maps (Figure 2, Figure S1).

**Figure 2.**
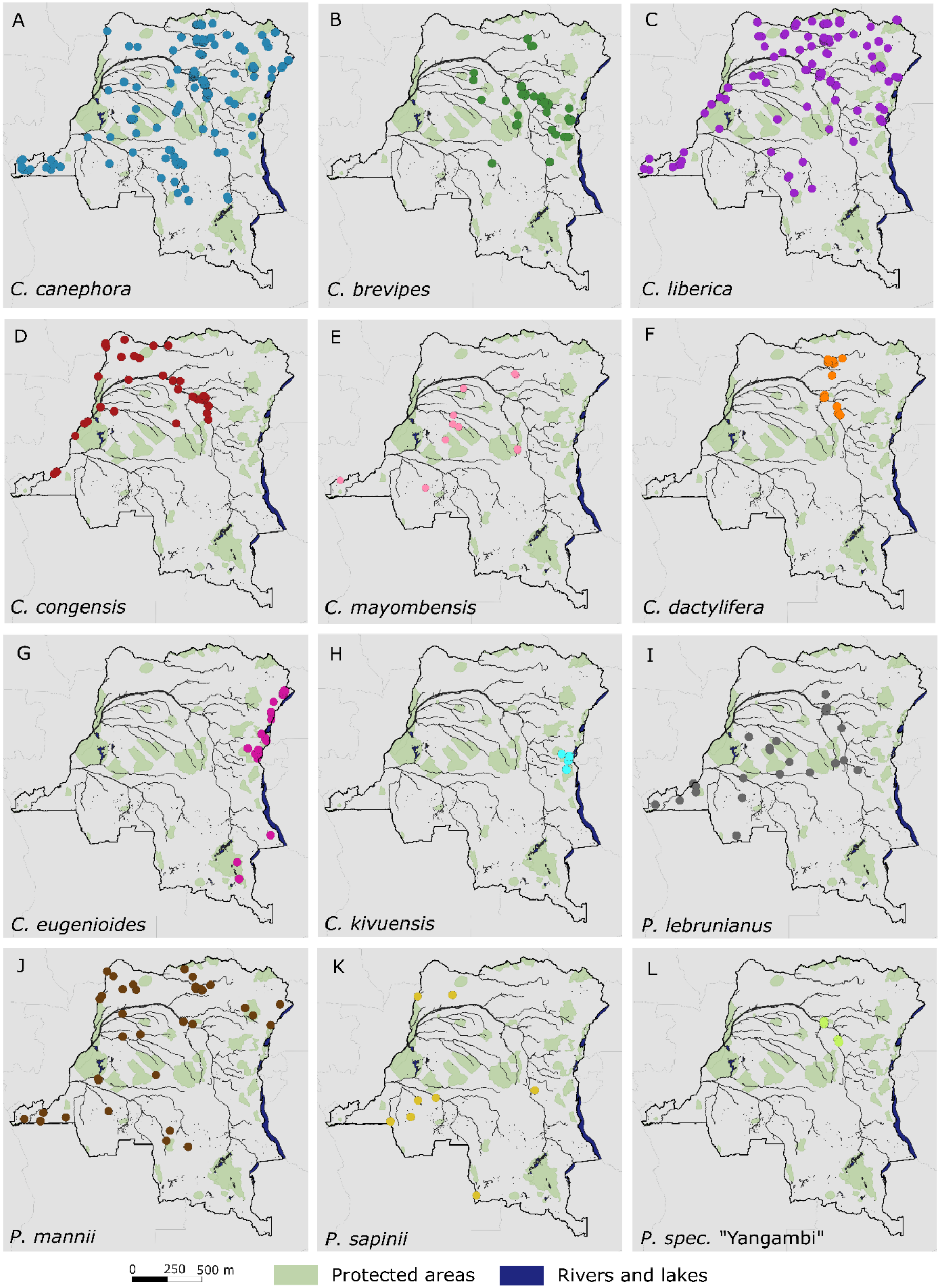
A-L: Overview of the distribution of the twelve indigenous coffee species of the DRC, visualized along river and lakes and protected areas (UNEP-WCMC and IUCN, 2026).

Based on the available occurrences, *C. canephora* (n = 889) exhibits a broad distribution across the DRC, with the exception of the southernmost regions. Similarly, *C. liberica* (n = 183) shows a widespread distribution, also absent from the southern part of the country. In contrast, *C. congensis* (n = 43) is primarily restricted to the central-western region, with occurrences concentrated along the Congo and Ubangi River and their tributaries, in particular on the riverbanks and islands. *C. brevipes* (n = 117) occurs in the central and eastern parts of the country. *C. dactylifera* (n = 148) is confined to the north-central region of the DRC, whereas *C. kivuensis* (n = 35) is restricted to the eastern-central region. *C. eugenioides* (n = 31) is recorded exclusively in eastern DRC, spanning a north–south distribution within that region; notably, no records in the DRC have been documented more recently than 1970 for this species. *C. mayombensis* (=12) is distributed across western and central DRC, although its available occurrence records are sparse.

Among the *Psilanthus* taxa, *P*. *mannii* (n = 44) exhibits the broadest distribution, occurring across the country except for the central-eastern and southern regions*. P. lebrunianus* (n = 43) is distributed across central and western DRC. In contrast, *P. sapinii* (n = 8) shows a disjunct distribution pattern, with all records dated 1952 or earlier. Finally, *P.* sp. “Yangambi” (n = 43) is restricted to Tshopo Province in central DRC.

### 3.2 *Coffea* Climate envelopes

Species-specific climate niches were characterized using four Worldclim variables (Fick and Hijman, 2017): annual mean temperature (BIO1), temperature seasonality (BIO4), annual precipitation (BIO12), and precipitation seasonality (BIO15) (Figure 3).

**Figure 3.**
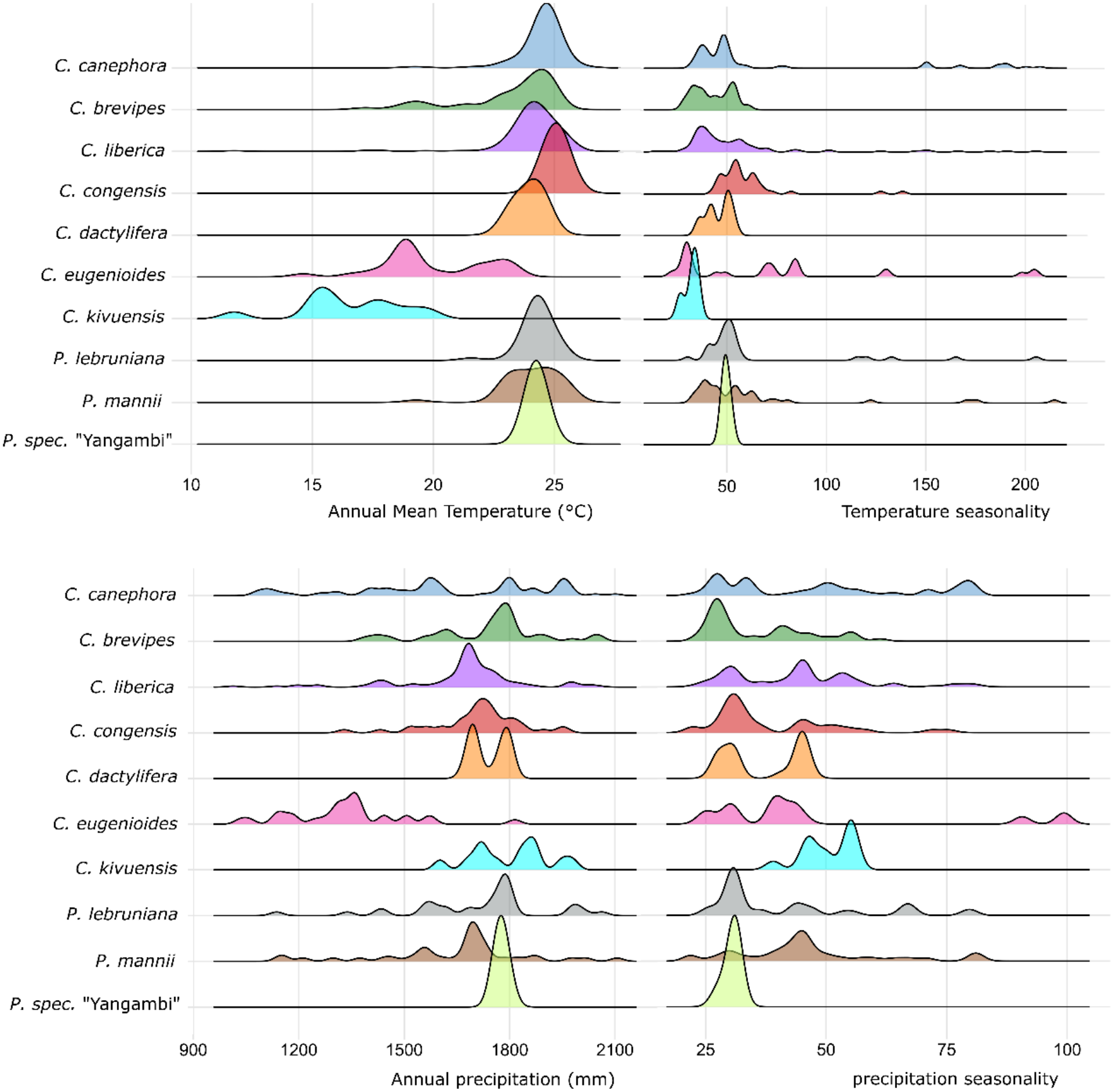
Ridgeline density plots of the climate envelopes of ten coffee species based for four Worldclim variables: BIO1: annual mean temperature, BIO4: temperature seasonality, BIO12: annual precipitation, BIO15: precipitation seasonality (Fick and Hijman, 2017).

For annual mean temperature, most species show a distribution centered around 23 - 25°C, including *C. canephora*, *C. congensis*, *C. dactylifera*, *C. liberica*, *P. lebrunianus*, *P. mannii*, and *P.* spec. *“Yangambi”*. *C. brevipes* occupies a broader mean temperature distribution (18 – 25°C), reflected by its presence both in the Congo basin and in montane forest areas. *C. eugenioides* extends towards cooler conditions (14 – 24°C) and *C. kivuensis* occupies a distinctly cooler range (11 – 20°C) consistent with its montane distribution. Temperature seasonality is more uniform across species with the exception of *C. eugenioides* showing relatively broad variation in temperature seasonality.

Most species occur in zones with an annual precipitation between 1500 and 2000 mm, with *C. canephora, P. lebrunianus, and P. mannii* displaying a broader range (around 1000 to 2000 mm). *C. eugenioides* grows mostly in regions with less precipitation. Precipitation seasonality follows a similar pattern with most species concentrated at low values with *C. kivuensis* displaying relatively higher precipitation seasonality.

### 3.3 IUCN preliminary country level assessment

Based on the IUCN Red List Criterion B, preliminary national conservation assessments were derived from the Extent of Occurrence (EOO) and Area of Occupancy (AOO) for each species (Table 2). EOO values indicated that most species maintain relatively wide geographical ranges across the Democratic Republic of the Congo (DRC), with several taxa exceeding 100,000 km² and classified as Least Concern under Criterion B1. *C. canephora* showed the largest range (EOO = 1,860,195 km²), followed by *C. liberica* (1,642,561 km²) and *P. mannii* (1,607,718 km²). In contrast, extremely restricted ranges were observed for *P. spec.* “Yangambi” (EOO = 1,896 km²) and *C. kivuensis* (3,690 km²), both of which would be classified as Endangered under Criterion B1.

**Table 2.** Overview of the IUCN preliminary conservation assessments based exclusively on criterion B1: EOO and B1: AOO (IUCN Standards and Petitions Committee, 2024).

| Species | Extent of occurrences |  | Area of occupancy |  |
|  | EOO km2 | IUCN cat | AOO km<sup>2</sup> | IUCN cat |
|---|---|---|---|---|
| *C. canephora* | 1,860,195 | LC | 932 | VU |
| *C. liberica* | 1,642,561 | LC | 436 | **EN** |
| *C. brevipes* | 475,954 | LC | 188 | **EN** |
| *C. congensis* | 638,142 | LC | 68 | **EN** |
| *C. dactylifera* | 42,603 | LC | 160 | **EN** |
| *C. kivuensis* | 3,690 | **EN** | 44 | **EN** |
| *C. eugenioides* | 249,305 | LC | 108 | **EN** |
| *P. lebrunianus* | 748,125 | LC | 140 | **EN** |
| *P. mannii* | 1,607,718 | LC | 156 | **EN** |
| *P. sapinii* | 944,609 | LC | 32 | **EN** |
| *P.* spec*. “Yangambi”* | 1,896 | **EN** | 44 | **EN** |

In contrast, AOO values revealed substantially higher levels of conservation concern. *C. canephora* is classified as Vulnerable, all other species are classified as Endangered under criterion B2 due to limited AOO. The highest AOO was observed in *C. canephora* (932 km²; Vulnerable), whereas several species exhibited highly restricted AOO values below 100 km², including *P. sapinii* (32 km²), *P. spec.* “Yangambi” (44 km²), and *C. kivuensis* (44 km²), all of which are assessed as Endangered under Criterion B2.

### 3.4 Current conservation status: protected area coverage and deforestation

The proportion of occurrence records falling within protected areas, as well as the number of distinct protected areas in which each species was recorded, varied considerably across species (Figure 4). For most species, the majority of occurrences fell outside protected areas. This pattern was most extreme in *P. sapinii*, all of whose records fell outside protected areas. High numbers of unprotected records were also observed in *C. dactylifera* (1 distinct protected area), *C. brevipes* (2 distinct protected areas), *C. congensis* (3 distinct protected areas), *C. eugenioides* (3 distinct protected areas), *P. mannii* (6 distinct protected areas), *C. canephora* (8 distinct protected areas), and *C. liberica* (with 10 distinct protected areas). However, the latter three are notable for occurring across a comparatively large number of distinct protected sites. Species with relatively more occurrences within protected areas included *C. mayombensis* (2 distinct protected areas), *P. lebrunianus* (3 distinct protected areas), *P*. spec. “Yangambi” (1 distinct protected area), and *C. kivuensis* (2 distinct protected areas). However, the latter two are characterized by restricted distribution ranges. When ranking protected areas by species diversity, the Yangambi biosphere reserve harbored the highest diversity, with seven different *Coffea* and *Psilanthus* species recorded within its boundaries (Table 2). Other important protected areas included Lomami (5 different species), Virunga National Park (4 different species), and Salonga (4 different species). Notably, all four species recorded in Virunga National Park are represented exclusively by historical records.

**Figure 4.**
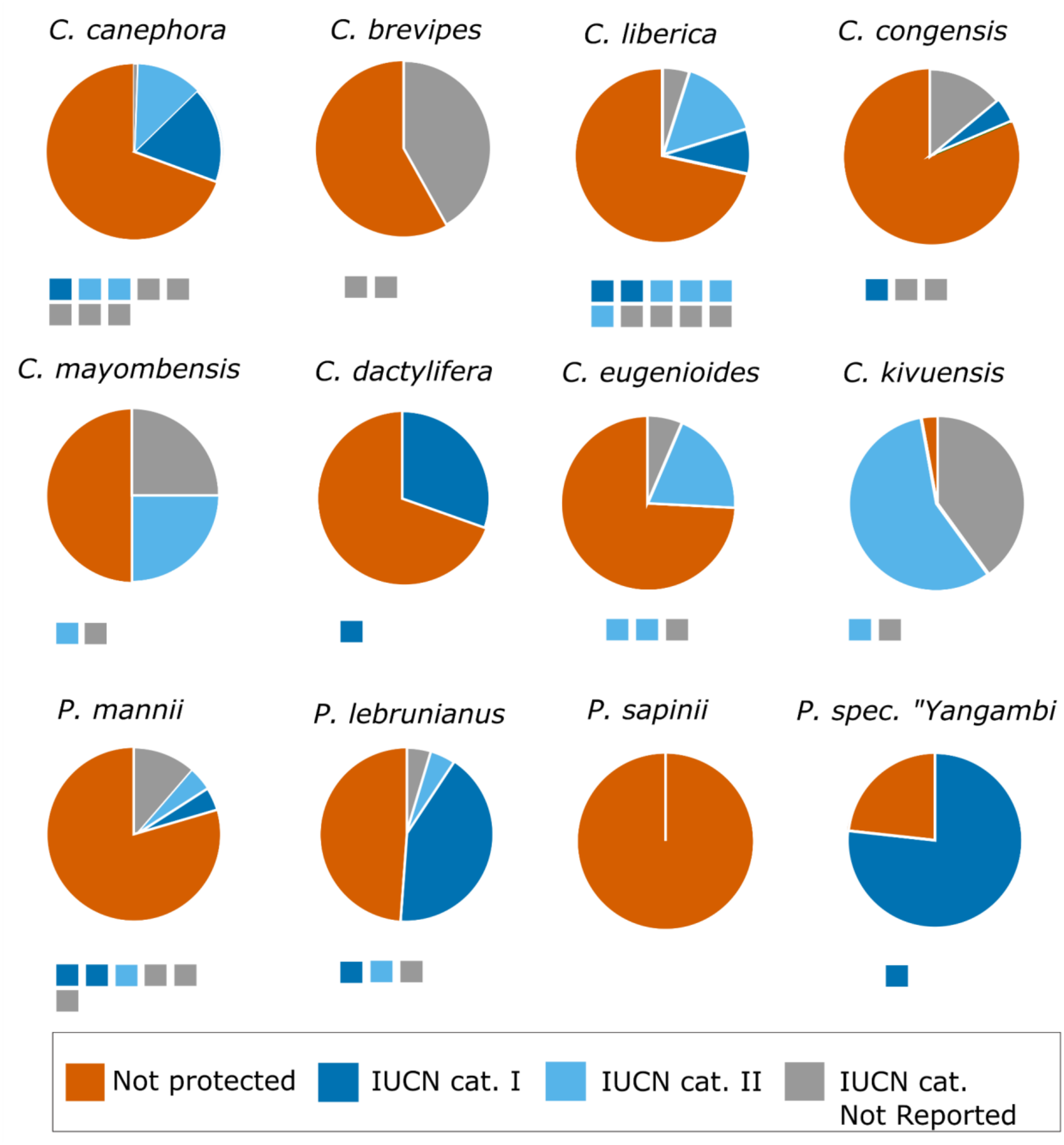
Proportions of protected and unprotected occurrences across coffee species. Protected records are divided into three groups based on the IUCN categories (I: strict nature reserve, II: national park, and not reported). Blocks below the pie charts represent the number of different protected areas in which the species occur.

To further evaluate current conservation status, occurrence records were overlaid with current forest cover to identify records likely already lost to deforestation, and with projected future forest cover to identify occurrences at risk by forest degradation by 2100 (Figure 5). *C. congensis* was most affected by deforestation, followed by *C. eugenioides*, *P. mannii*, and *P. sapinii*. Under future protections, *C. brevipes* and *C. kivuensis* were identified as most likely to be strongly affected by forest degradation by 2100.

**Figure 5.**
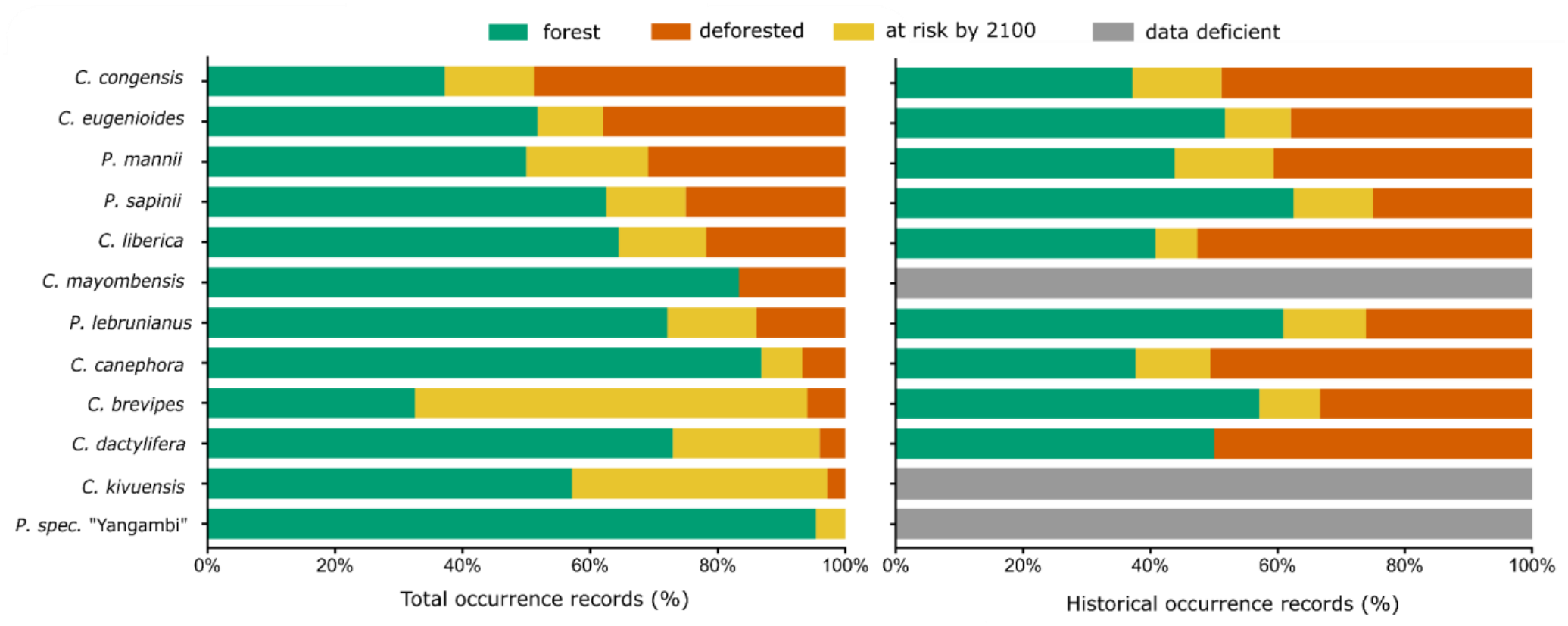
Percentages of occurrences with confirmed forest habitat, occurrences likely lost due to deforestation, and occurrences at risk for forest degradation by 2100 based on the LUH2-ISIMIP2b harmonized global land-use dataset (2015–2100) (Chini et al., 2020) under the RCP 6.0 scenario, or data deficient species (≤ 5 unique occurrences). Results are visualized based on two data sets: the complete unique occurrences data (left) and a historical subset of the unique occurrences (up to 2010) (right).

Because recent occurrence records show a bias towards denser sampling and an uneven distribution of sampling efforts among species, results were additionally visualized using only historical records (up to 2010) to provide a more balanced comparison across species. Species with too few records (≤ 5 unique occurrences) were considered data deficient and excluded from this analysis. Historical sample sizes were as follows: *C. canephora*: 85; *C. liberica*: 76, *C. congensis*: 43, *P. mannii*: 32, *C. eugenioides*: 29, *P. lebrunianus:* 23, *C. brevipes*: 21, *P. sapinii:* 8, *C. dactylifera*: 6, *C. mayombensis*: 1, *C. kivuensis*: 1, and *P. spec*. “Yangambi“: 1. Based on this historical subset, deforestation pressure appeared more evenly distributed across species.

**Table 3.** Overview of the most diverse protected areas of the DRC. Between brackets are the species of which occurrences within the protected area are likely lost due to deforestation. The column ‘Historical species’ highlights the species of which exclusively historical records (up to 2010) are present in the area.

| Name | N° of species | Species list | Historical species | IUCN cat. |
|---|---|---|---|---|
| Yangambi | 7 | *C. canephora, C. congensis, C. liberica, C. dactylifera, P. lebrunianus, P. mannii, P. spec. “Yangambi”* | *C. congensis* | I: Strict nature reserve |
| Lomami National Park | 5 | *C. canephora, C. brevipes, C. liberica, C. mayombensis, (P. lebrunianus)* | *C. brevipes* | Not Reported |
| Virunga National Park | 4 | *C. canephora, C. liberica, C. eugenioides, P. mannii* | *C. canephora, C. liberica, C. eugenioides, P. mannii* | Not Reported |
| Salonga National Park | 4 | *C. canephora, (C. liberica), C. mayombensis, P. lebrunianus* | *C. liberica* | II: National Park |
| Itombwe | 3 | *C. canephora, C. brevipes, C. kivuensis* | / | Not Reported |
| Okapis | 3 | *C. canephora, C. liberica, P. mannii* | *P. mannii* | II: National Park |

### 3.5 Priority areas for in situ conservation

To identify key areas for wild *Coffea* conservation, a species diversity hotspot map was constructed (Figure 6). Building on this, a complementarity analysis was performed to identify priority areas (50 × 50 km grid cells) for conservation planning, selecting the minimum number of grid cells required to ensure that every species was represented in at least three areas. This analysis was conducted twice: once using the full occurrence dataset (A), and once excluding occurrences classified as deforested (B) (see section 2.5). Comparing results from both datasets allows for a more complete interpretation. Dataset B provided a stronger guarantee of actually meeting the conservation targets, since it is based only on records with confirmed remaining habitat. However, given the coarse resolution of the 50 × 50 km grid, cells containing now-deforested occurrence records may still harbor other, undetected populations of the same species elsewhere within that cell, meaning their exclusion could underestimate the conservation value of these areas.

**Figure 6.**
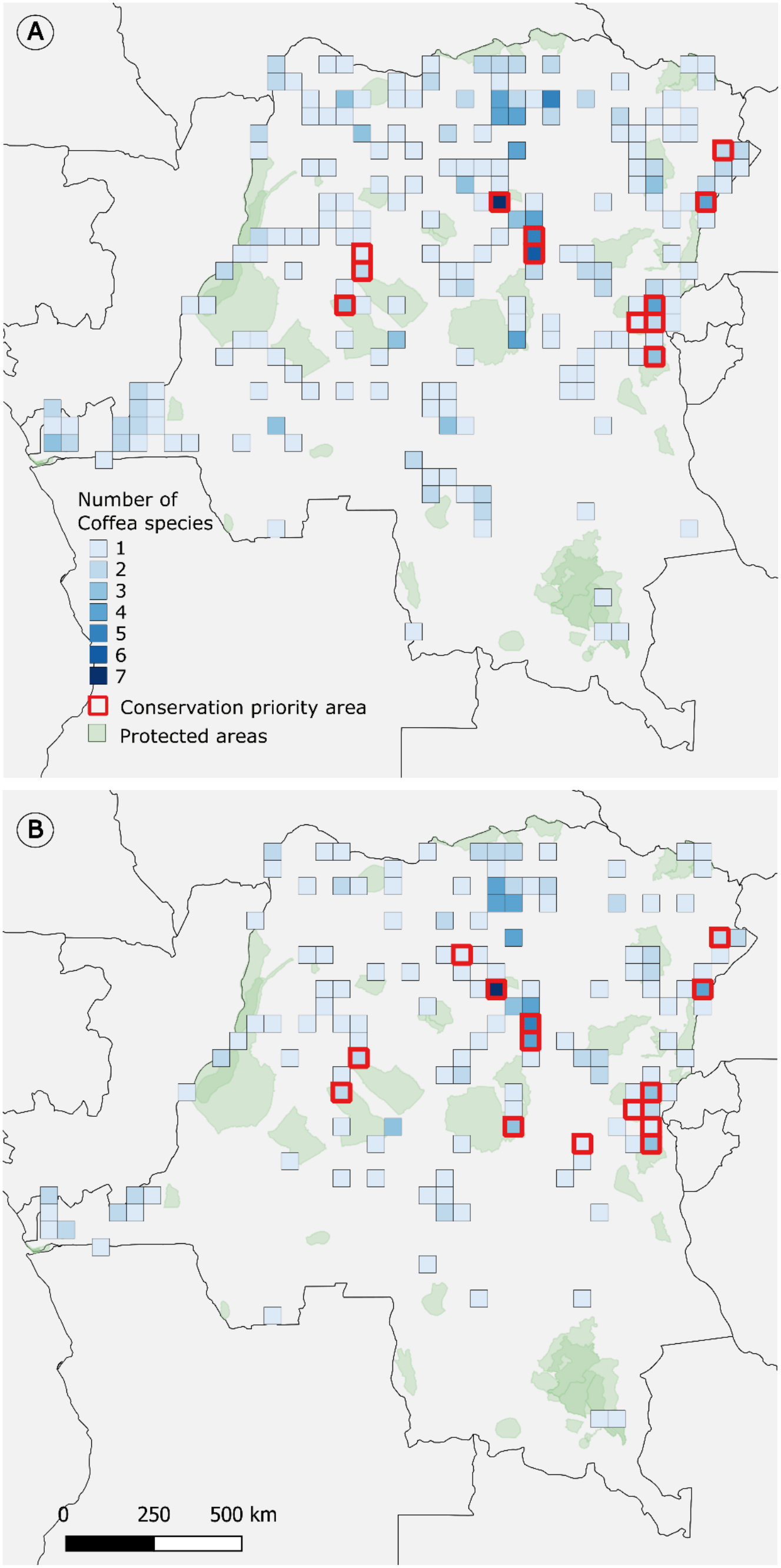
Species diversity hotspots across DRC, visualized along the protected areas (UNEP-WCMC and IUCN, 2026). Red squares indicate areas (50 × 50 km) identified as priority areas for wild coffee conservation through a complementarity analysis. A: output of the analysis using all occurrence data; B: output of the analysis using only occurrences with confirmed current forest habitat (see 2.5).

When performing the analysis with dataset A, 12 priority areas were selected, whereas with dataset B, 14 priority areas were selected. The majority of selected areas were common to both analyses. In the central region, the areas around Yangambi and Ubundu were consistently identified as important. The area encompassing the Yangambi nature reserve represents populations of *C. canephora*, *C. congensis*, *C. dactylifera*, *P. lebrunianus*, *C. liberica*, *P. mannii,* and *P.* spec. “Yangambi”. The two areas surrounding the city of Ubundu represent populations of *C. brevipes*, *C. canephora*, *C. congensis*, *C. dactylifera,* and *P.* spec. “Yangambi”.

In the east, the areas around the Kahuzi-Biega and Itombwe nature reserves were selected as priority conservation areas in both analyses, containing populations of *C. brevipes*, *C. canephora*, *C. eugenioides*, *C. kivuensis,* and *C. liberica*. In the northeast, a northern area of Virunga National Park was selected in both analyses, representing populations of *C. canephora*, *C. eugenioides*, *C. liberica,* and *P. mannii*. An area approximately 100 km north of Virunga was also selected in both analyses, representing populations of *C. eugenioides* and *P. mannii*. To the west, both analyses selected an area within Salonga National Park, representing populations of *C. canephora* and *C. mayombensis*, as well as an area at the northern edge of the park, representing populations of *P. lebrunianus* and *C. mayombensis*.

When accounting for the loss of occurrences due to deforestation, additional areas were selected: Lomami National Park (*C. canephora*, *C. liberica* and *C. mayombensis*), an area northwest of Yangambi (*C. congensis*), and an area south of the village of Pangi (*P. lebrunianus*). A complete overview of the species occurring in each selected area is provided in Figure S2.

Figure 6. Species diversity hotspots across DRC, visualized along the protected areas (UNEP-WCMC and IUCN, 2026). Red squares indicate areas (50 × 50 km) identified as priority areas for wild coffee conservation through a complementarity analysis. A: output of the analysis using all occurrence data; B: output of the analysis using only occurrences with confirmed current forest habitat (see 2.5).

## 4. Discussion

This study provides the first integrated spatial assessment of DRC’s wild *Coffea* resources and where the currently known diversity is best conserved. Moreover, these results offer a concrete basis for targeting future field exploration and in-situ conservation planning in the country. This addresses a critical knowledge gap, given the country’s importance both as a center of wild *Coffea* diversity and a center of origin of cultivated Robusta. We identified eight indigenous *Coffea* and four *Psilanthus* species in DRC: *C. canephora*, *C. brevipes*, *C. congensis*, *C. liberica*, *C. mayombensis*, *C. eugenioides*, *C. kivuensis*, *C. dactylifera*, *P. lebrunianus*, *P. mannii*, *P. sapinii,* and *P. spec.* “Yangambi”, and our findings reveal substantial variation in distribution range, climate niche breadth, exposure to habitat loss, and current conservation status among species.

Our distribution mapping provides the first comprehensive, rigorously verified overview of occurrence records for each species, offering a reliable spatial baseline for future conservation and taxonomic research. The majority of DRC wild coffee species show a relatively broad distribution across the country. Exceptions include *C. kivuensis* and *C. eugenioides*, which are restricted to submontane and montane areas, and *C. dactylifera* and *P. spec.* “Yangambi”, which are confined to lowland forests of the north-central region. For several species, however, the available occurrence data remain limited, likely resulting in an incomplete picture of their true distribution and variability. *C. mayombensis*, for instance, is known from only twelve unique records despite occurring across a rather broad geographic range. This sparsity could reflect the species’ rarity or its poor characterization, and results in its poor recognition in the field. Some studies (Stoffelen 1998; Robbrecht et al., 2025; P S pers. observation) have suggested that *C. mayombensis* may in fact comprise multiple distinct (sub)species, a hypothesis supported by preliminary genetic evidence (Hamon et al., 2017, unpublished data). Targeted sampling of this ‘species’ and further taxonomic characterization is needed to improve future field work and studies. Sampling gaps are even more pronounced for *C. eugenioides* and *P. sapinii*. All available records of *C. eugenioides* date from 1970 or earlier, meaning its current distribution is not documented and its status in the DRC is effectively unknown, renewed field surveys targeting this species are urgently needed. The situation is even more acute for *P. sapinii*, represented by only eight unique records, all dating from 1952 or earlier and showing a disjunct distribution pattern. Dedicated surveys are therefore required both to verify whether the species still persists in the DRC and, if so, to characterize its habitat requirements.

Notably, a large number of wild coffee species, outside DRC, have received far less scientific attention than those addressed in this study. The sampling gap identified here therefore suggests that the true knowledge gap across the genus is likely far more severe for the many wild coffee that remain almost entirely unstudied. A comparable sample gap was recently addressed for *C. dactylifera*, whose known distribution was thought to be highly restricted based on historical records alone. Targeted field sampling subsequently revealed the species at several additional locations, substantially expanding its documented range (Tas et al., 2026). This case illustrates the value of dedicated field surveys in revealing the true extent of poorly documented wild coffee species in the DRC. Beyond geographical range, the climate envelope of each species provides an indication of vulnerability to climate change. Species with a narrow climate niche, such as *C. kivuensis*, *C. dactylifera,* and *P. spec.* “Yangambi”, are likely to be more susceptible to climate change, and for *C. kivuensis*, adapted to the cooler climates of the montane regions, this might be especially of concern (Anthony et al., 2026).

Concerning the IUCN preliminary country level assessment, a big discrepancy exists between EOO (extent of occurrences) and AOO (area of occurrences). While most species, with the exception of *C. kivuensis* and *P. spec.* “Yangambi”, are classified as Least Concern based on EOO, whereas considering AOO all species, except *C. canephora*, are classified as Endangered. This discrepancy is linked to the limited and spatially clustered occurrence data available for the DRC (Sosef et al., 2017), which affects AOO more directly than EOO. However, this pattern also reflects a widely reported limitation of EOO, as it is calculated from a convex hull around scattered records, it can substantially overestimate a species’ effective range when populations are patchily distributed (Syfert et al., 2014). AOO-based assessments may therefore better reflect true extinction risk, reinforcing the conclusion of Davis et al. (2019) that wild coffee species face disproportionately high extinction risk. These results remain preliminary, as a full IUCN Red List assessment under Criterion B requires not only EOO and AOO data, but also evidence for at least two or three additional conditions: (a) a severely fragmented distribution or an extremely limited number of locations; (b) continuing decline in extent, area, quality of habitat, or number of locations; or (c) extreme fluctuations in these parameters. Assessing these conditions requires population trend data which is currently unavailable for the DRC coffee species (IUCN Standards and Petitions Committee, 2024).

The majority of occurrences are located outside protected areas, and some species have occurrences in only one or two protected areas, such as *C. dactylifera* (1), *P. spec. “Yangambi”* (1), *C. brevipes* (2), *C. mayombensis* (2). This underscores a substantial in situ conservation gap. The Yangambi biosphere reserve emerged as the most diverse site, harboring seven of the twelve indigenous species, which reinforced its long recognized importance not only for ex situ coffee genetic resources (Verleysen et al., 2023; Bollen et al., 2024) but also as an in situ refuge. However, the relatively high species diversity recorded within the Yangambi Biosphere Reserve is most likely a reflection of the extensive research conducted in this area, compared to other protected areas. Comparable sampling efforts elsewhere in the DRC might reveal similarly high levels of diversity. Virunga NP also emerged as an important protected area, harboring four coffee species, however, these are represented exclusively by historical records, reinforcing this protected area as a priority target for renewed field surveys. Overall, given that most DRC protected areas, including nature reserves, face increasing pressure from agricultural expansion, mining, and conflicts (Kipute et al., 2023; Ladewig, 2026), formal protection status alone does not guarantee long term persistence of the coffee populations they contain.

Overlaying historic occurrence records with forest cover data revealed that a substantial proportion of records for several species, most notably *C. congensis*, *C. eugenioides*, *P. mannii,* and *P. sapinii* are located in already deforested areas. This mirrors the wider trend of accelerating Congo Basin forest loss, driven mainly by smallholder agriculture (Anthony et al., 2026; Tyukavina et al., 2018). *C. brevipes* and *C. kivuensis* stand out as being projected to lose substantial additional forest cover by 2100. This is especially alarming for *C. kivuensis*, given its already small distribution range, which offers little buffer against further habitat loss.

*C. brevipes* raises a different concern. The species shows broad phenotypic variation between its western and eastern populations, yet the majority of populations projected to be at risk are located in eastern DRC. This disproportionate impact on eastern populations risks narrowing the species’ overall phenotypic and potentially genetic diversity. Notably, for both species the majority of projected forest loss is concentrated within the Itombwe nature reserve, suggesting that targeted conservation action within the reserve, along with protecting enforcement of the documented sites within Park Kahuzi-Biega (eastern DRC) could substantially reduce future risk for these two coffee species. The historical (till 2011) subset of occurrence records shows a more uniform pattern of deforestation across the species. This suggests that species-specific differences observed in the full dataset might reflect specially uneven sampling efforts rather than genuine differences in vulnerability. Moreover, historical records were more often sampled along rivers and roads, outside protected areas, whereas recent sampling has been more concentrated within protected areas. This underscores the need for a more systematic, range wide sampling, to improve the comparison of vulnerability to forest loss between species. Nonetheless, the present dataset provides a valuable indication of which currently known populations face the most immediate deforestation pressure, offering a practical starting point for prioritizing conservation efforts.

The complementarity analysis identified a relatively consistent set of priority areas across both the full and for deforestation corrected datasets, with the areas around Yangambi, Ubundu, Kahuzi-Biega, Itombwe, and Virunga National Park emerging as important conservation priorities for coffee species. These sites should be treated as priorities for future in situ conservation action, including strengthened protection or habitat restoration within existing reserves, and community-based conservation approaches where sites fall outside the formal protected-area network. It is important to note that the selected priority areas are inevitably shaped by the underlying sampling distribution: regions that have been more intensively surveyed, such as those around Yangambi, are more likely to be represented among the priority areas simply because more species have been recorded there, while poorly sampled regions may harbor equally important, but currently undetected, diversity. This sampling bias should be kept in mind when interpreting the selected priority areas, and highlights the need for expanded surveys in the currently under-sampled regions. Nonetheless, even with this limitation, the identified priority areas remain informative for conservation planning as they represent the best currently available evidence of where confirmed populations of multiple species co-occur, and can therefore guide immediate allocation of conservation resources, while broader sampling is carried out.

Our findings support the need for a dual conservation strategy for wild coffee species in the DRC. Realizing this strategy, however, will require renewed field surveys as sound conservation decisions cannot rest on the incomplete and outdated occurrence data currently available. In situ efforts should prioritize strengthening protection and monitoring at key diversity hotspots and sampling in underrepresented sites. Complementing this, the restricted AOO and high deforestation exposure documented for most species underscores the importance of ex situ conservation, particularly expanding field genebank collections (e.g. INERA Yangambi) to better represent vulnerable species. Given the agronomic potential already demonstrated for several wild coffee species, securing their genetic diversity through combined in situ and ex situ conservation is both a conservation priority and a safeguard for future coffee breeding.

## 5. Conclusion

This study provides the first integrated, country-level assessment of the distribution, climate envelopes, extinction risk, and conservation status of wild *Coffea* and *Psilantus* genetic resources in the DRC based on currently available occurrence data. It hence provides essential information for the development of a national in situ conservation strategy of these important crop wild relatives. Given the combined pressures of habitat loss and climate change, together with the demonstrated breeding value of Congolese coffee genetic resources, in situ action should be paired with complementary ex situ conservation. Our complementarity analysis identifies Yangambi, Ubundu, Kahuzi-Biega, Itombwe, and Virunga National Park as priority sites for in situ conservation, though these priorities remain shaped by uneven sampling efforts and should be further evaluated as survey coverage improves. Species with narrow climatic niches (*C. kivuensis*, *C. dactylifera*, *P. spec*. “Yangambi”) and those most exposed to land-use-driven deforestation (*C. brevipes*, *C. kivuensis*) warrant particular attention. Moreover, preliminary IUCN assessments, despite discrepancies in EOO/AOO estimates, consistently point to high extinction risk across the coffee species.

Finally, this study underscores that knowledge of DRC’s wild coffee resources remains incomplete and unevenly distributed. Recent fieldwork revealed new populations of *C. dactylifera* and a putative new species, *P*. *spec*. “Yangambi”. Yet other species (*P. sapinii, C*. *eugenioides*) and areas remain documented only by historical records, and taxonomic uncertainty persists for species such as *C. mayombensis*. Closing these gaps through renewed, systematic field surveys and taxonomic work is essential for reliable extinction risk assessment and effective conservation planning. Ultimately, safeguarding DRC’s wild *Coffea* and *Psilanthus* diversity is not only an urgent conservation priority but also essential to the coffee industry’s long-term sustainability, given the role of crop wild relatives in breeding climate- and disease-resilient cultivars and the importance of the DRC as centre of origin of *C. canephora* genetic resources and several of the close relatives of Arabica and robusta coffee.

## Supporting information

Annex

## 6. Acknowledgements

We would like to thank the Ministère de L’Environnement, Développement Durable et Nouvelle Économie du Climat (MEDDNEC) and Institut National pour l’Étude et la Recherche Agronomiques (INERA) for their assistance with preparing the field work and providing access to coffee genetic resources. The Center for International Forestry Research (CIFOR) for the logistic and administrative support during fieldwork. This study was funded by the Research Foundation-Flanders, research mandate granted to AT (FWO:1173725N), the Foundation for the promotion of biodiversity research in Africa, granted to AT and JK (SBBOA, www.sbboa.be) and the European Union’s 11th Development Fund (FED/2016/381–145) through the “Formation, Recherche et Environnement dans la Tshopo” (FORETS) project implemented by the Center for International Forestry Research (Agreement PLA-100653).

## 7. Data availability

Data and scripts are available on Zenodo at 10.5281/zenodo.25019165

