## Supplementary material for "Wild coffee genetic resources of the Democratic Republic of the Congo: diversity, distribution and conservation priorities": Annex

### Annex DRC resources

Table S1: Overview of the determination characteristics of the eight *Coffea* and four *Psilanthus* species of the DRC.

| species | Distinguishing characteristic |
| --- | --- |
| *C. brevipes* | Orthotropic branch internodes much shorter than plagiotropic; inflorescence sub-sessile; gynoecium fully enclosed by calyculus, which enlarges after fertilization and persists around the mature fruit base |
| *C. canephora* | Large to very large leaves with drip tip >1 cm (cuspidate); little to no exudate; fruit nearly round with longitudinal groove at septum |
| *C. liberica* | Very large, glossy leaves with short drip tip (acute to apiculate); often abundant exudate on young inflorescences and buds |
| *C. dactylifera* | Small, finger-like domatia; small elliptic fruit with very thin flesh, no longitudinal groove |
| *C. congensis* | Pedunculate inflorescence; light pubescence on veins and gynoecium |
| *C. kivuensis* | Pedunculate inflorescence; fruit elliptic to obovate, no distinct groove, glabrous |
| *C. mayombensis* | Obovate to narrowly obovate leaves; elliptic to obovate fruit |
| *C. eugenioides* | Small elliptic leaves; inflorescence on long, thin peduncle with reduced calyculi; fruit round to elliptic with longitudinal groove at septum |
| *P. lebrunianus* | Spatulate to subspatulate drip tip; immature fruit white, turning red or purple at maturity; longitudinal groove at septum |
| *P. mannii* | Gynoecium and fruit obovate with 4–6 lanceolate calyx lobes and 4–6 longitudinal ribs; immature fruit green turning dark purple to black; leaf veins glabrous |
| *P. sapinii* | Gynoecium and fruit broadly elliptic with 4–6 lanceolate calyx lobes and 4–6 longitudinal ribs; immature fruit green turning red-brown; light pubescence on abaxial leaf veins |
| *P. spec. "Yangambi"* | Gynoecium and fruit elliptic, without calyx; obovate fruit green turning dark purple to black at maturity |

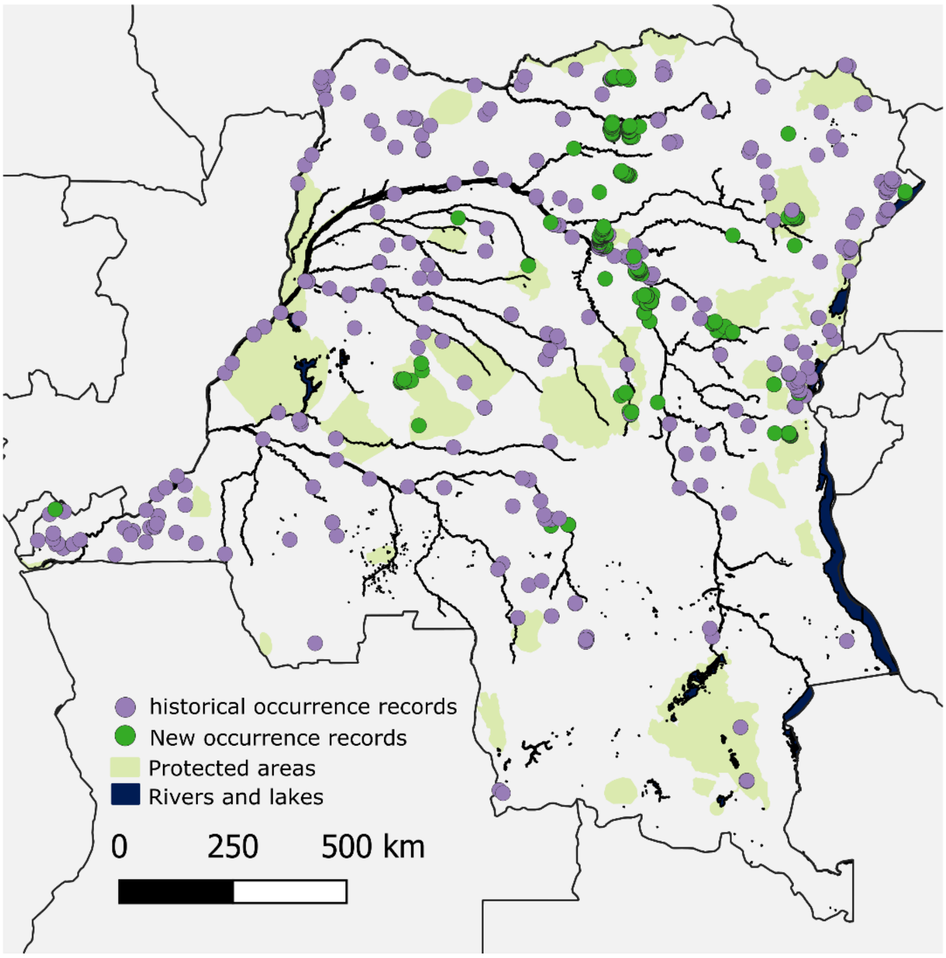


Figure S1: Overview of the sampling range of the occurrences, historical records indicated in purple, recent records (2011-…) indicated in green, visualized along river and lakes and protected areas (UNEP-WCMC and IUCN, 2026).

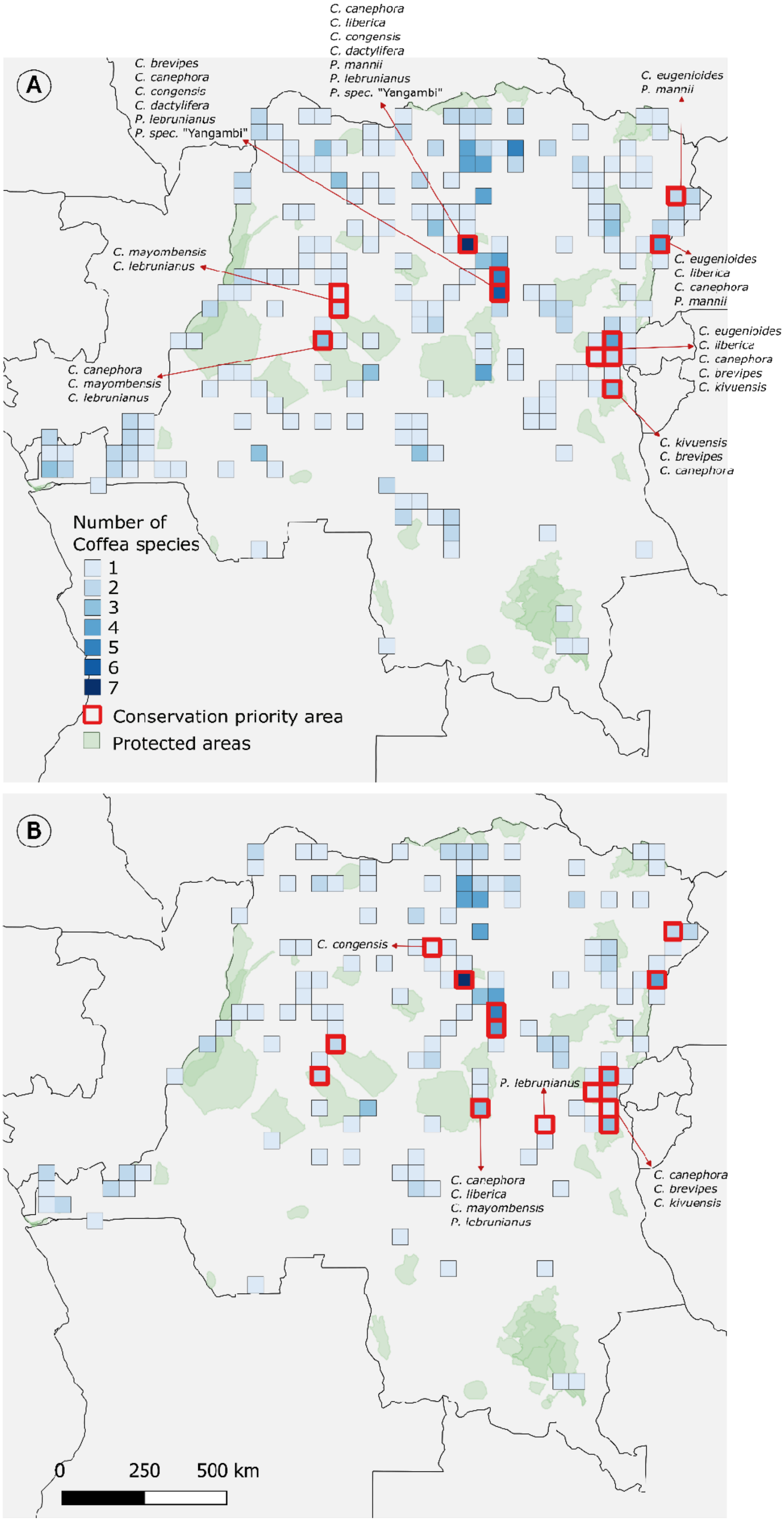

A
C. brevipes
C. canephora
C. congensis
C. dactylifera
P. lebrunianus
P. spec. "Yangambi"
C. canephora
C. liberica
C. congensis
C. dactylifera
P. mannii
P. lebrunianus
P. spec. "Yangambi"
C. eugenioides
P. mannii
C. mayombensis
C. lebrunianus
C. eugenioides
C. liberica
C. canephora
P. mannii
C. eugenioides
C. liberica
C. canephora
C. brevipes
C. kivuensis
C. canephora
C. mayombensis
C. lebrunianus
C. kivuensis
C. brevipes
C. canephora
Number of Coffea species
1
2
3
4
5
6
7
Conservation priority area
Protected areas
B
C. congensis
P. lebrunianus
C. canephora
C. liberica
C. mayombensis
P. lebrunianus
C. canephora
C. brevipes
C. kivuensis
0 250 500 km

Figure S2: Species diversity hotspots across DRC and priority areas for conservation, with visualization of the species occurring in each priority area. A: output of the analysis using all occurrence data; B: output of the analysis using only occurrences with confirmed current forest habitat (see 2.5).
